# Sex-Biased Development of Postsynaptic Scaffolds and Receptors in Human Visual Cortex

**DOI:** 10.64898/2026.12.17.774876

**Authors:** Leanne Monteiro, Faris Abuain, Nadine Barone, Maheshwar Panday, Kathryn M. Murphy

**Affiliations:** McMaster Neuroscience Graduate Program, McMaster University, Hamilton, ON, L8S 4K1, Canada; Department of Psychology, Neuroscience & Behaviour, McMaster University, Hamilton, ON, L8S 4K1, Canada

**Keywords:** PSD-95, Gephyrin, scaffolding proteins, human, visual cortex, sex differences, lifespan, development

## Abstract

Postsynaptic scaffolding proteins PSD-95 and gephyrin regulate excitatory and inhibitory synapse maturation, but whether their developmental patterns differ between females and males in the human visual cortex (V1) remains poorly understood. Here, we characterized developmental patterns of PSD-95, gephyrin, and associated glutamatergic (GluN1, GluN2A, GluN2B, GluA2) and GABAergic (GABAAα1, GABAAα2, and GABAAα3) receptor subunits in female and male human V1. We integrated five proteomic datasets comprising 59 human donors of both sexes, spanning 20 days to 80 years. Using LOESS trajectory modelling, Fréchet distance, and Differential Expression–Sliding Window Analysis (DE-SWAN), we examined developmental relationships among proteins and identified ages of significant sex-biased expression. In homogenate, PSD-95 and gephyrin expression peaked at 5-7 years in females and 8-10 years in males. In synaptoneurosome, scaffold development in males resembled that in the homogenate but was delayed by 3–4 years. In contrast, scaffold development in the synaptoneurosome fraction in females differed from that in the homogenate. Receptor–scaffold trajectory analyses identified contrasting developmental relationships in females and males. In males, mature-associated receptor subunits (GluN2A, GluA2, and GABAAα1) showed greater similarity to their associated scaffolds than immature-associated subunits, whereas females exhibited a more continuous range of relationships. Male-biased expression was concentrated around 9 years, when seven of eleven protein measurements showed significant sex differences, whereas female-biased expression was predominantly GABAergic and distributed across a broader developmental period. These findings identify sex-biased temporal organization of postsynaptic proteins in human V1, providing a molecular framework for investigating developmental regulation of visual cortical plasticity.

## Introduction

The postsynaptic scaffolding proteins PSD-95 and gephyrin are key components of synaptic development, helping regulate synaptic strength, excitatory and inhibitory synapse number, and the physiological excitation–inhibition (E-I) balance (Prange et al., 2004; Lardi-Studler et al., 2007; Keith and El-Husseini, 2008; McEachern et al., 2020). In the visual cortex (V1) of both animal models and humans, developmental increases in the total pool of these proteins peak near the end of the sensitive period for visual experience-dependent plasticity (Pinto et al., 2013, 2015). Animal models show that these increases are associated with synaptic maturation, including stabilization, receptor clustering, and changes in spine dynamics that contribute to the closure of ocular dominance plasticity (Petrini et al., 2014; Huang et al., 2015; Yusifov et al., 2021). However, since most of these studies were done in male animals or did not examine sex, we know little about whether the molecular organization of excitatory and inhibitory synapses develops similarly in females and males. Sex differences in the development of these scaffolds in V1 could affect plasticity, visual perception and recovery from amblyopia (Handa and McGivern, 2015; Jia et al., 2022; Murphy et al., 2026).

In animal models, eye opening redistributes PSD-95 to dendrites and synapses in V1 (Yoshii et al., 2003), where PSD-95 is preferentially associated with GluN2A-containing NMDARs (Yoshii et al., 2003) and AMPARs (Huang et al., 2015), resulting in shorter NMDA-EPSC decay and faster AMPA-mediated transmission (Jones and Baughman, 1988; Carmignoto and Vicini, 1992; Sun et al., 2017). Increased PSD-95 also contributes to CP closure (Huang et al., 2015) by stabilizing mature synapses and restricting juvenile-like experience-dependent plasticity (Yusifov et al., 2021). A few days of monocular deprivation (MD) during the CP reduces synaptic PSD-95 but has much less impact in adults (Yoshii et al., 2003; Beshara et al., 2015), showing that synaptic PSD-95 is sensitive to both increases and decreases in visual experience during the CP.

Fewer studies have examined gephyrin’s role in V1 development and plasticity. However, several biochemical studies show that gephyrin facilitates the clustering, stabilization, and retention of GABA_A_Rs at synapses through interactions with α subunits (Tretter et al., 2008; Saiepour et al., 2010; Mukherjee et al., 2011). These interactions contribute to GABA_A_R development by stabilizing GABA_A_α1 at the synapse, altering receptor kinetics and producing faster inhibitory responses (Eyre et al., 2012). Although the effects of eye opening on gephyrin have not been established, the total gephyrin pool in rat V1 shows a transient peak at the end of the CP that might contribute to a change in the E-I balance (Pinto et al., 2013). During the CP, a few days of MD increases gephyrin at inhibitory synapses in layers ⅔ and 4 (Petrini et al., 2014; Kannan et al., 2016). In contrast, MD in young adults reduces gephyrin expression in V1 homogenates (Beshara et al., 2015). These findings show that gephyrin is sensitive to changes in visual experience during the CP and adulthood, although its role in CP closure remains unclear.

Although animal studies of other brain regions have found sex differences in scaffolds (Murphy et al., 2020; Kolmogorova and Ismail, 2021; Vivi et al., 2023; Campbell et al., 2024), sex differences in V1 have not been studied. Here, we compare the lifespan development of PSD-95, gephyrin, and selected glutamatergic and GABAergic receptor subunits in female and male human V1, examining sex differences in scaffold development between total and synaptic-enriched protein fractions, relationships between synaptic scaffold and receptor development, and age-dependent sex differences.

## Methods

### Human V1 proteomic data

The Hamilton Integrated Research Ethics Board approved this study. We studied the development of PSD-95, gephyrin and a collection of 4 glutamatergic (GluN1, GluN2A, GluN2B, GluA2) and 3 GABAergic (GABA_A_α1, GABA_A_α2, and GABA_A_α3) receptor subunits in female and male human V1. We combined data from 5 proteomic studies for 59 samples (f=23) spanning postnatal ages 20 days to 80 years. The datasets included whole homogenate (Pinto et al., 2015; Carlyle et al., 2017) and synaptoneurosome preparations (Pinto et al., 2010, 2015; Siu et al., 2017; Wang et al., 2023)(Fig. 1A-B). Detailed descriptions of tissue collection, sample preparation, fractionation, protein quantification, and data preprocessing are provided in the original publications. The Carlyle et al. (2017) and Wang et al. (2023) proteomic datasets are publicly available through ProteomeXchange accession numbers PXD005445 and PXD042068, respectively.

**Figure 1.**
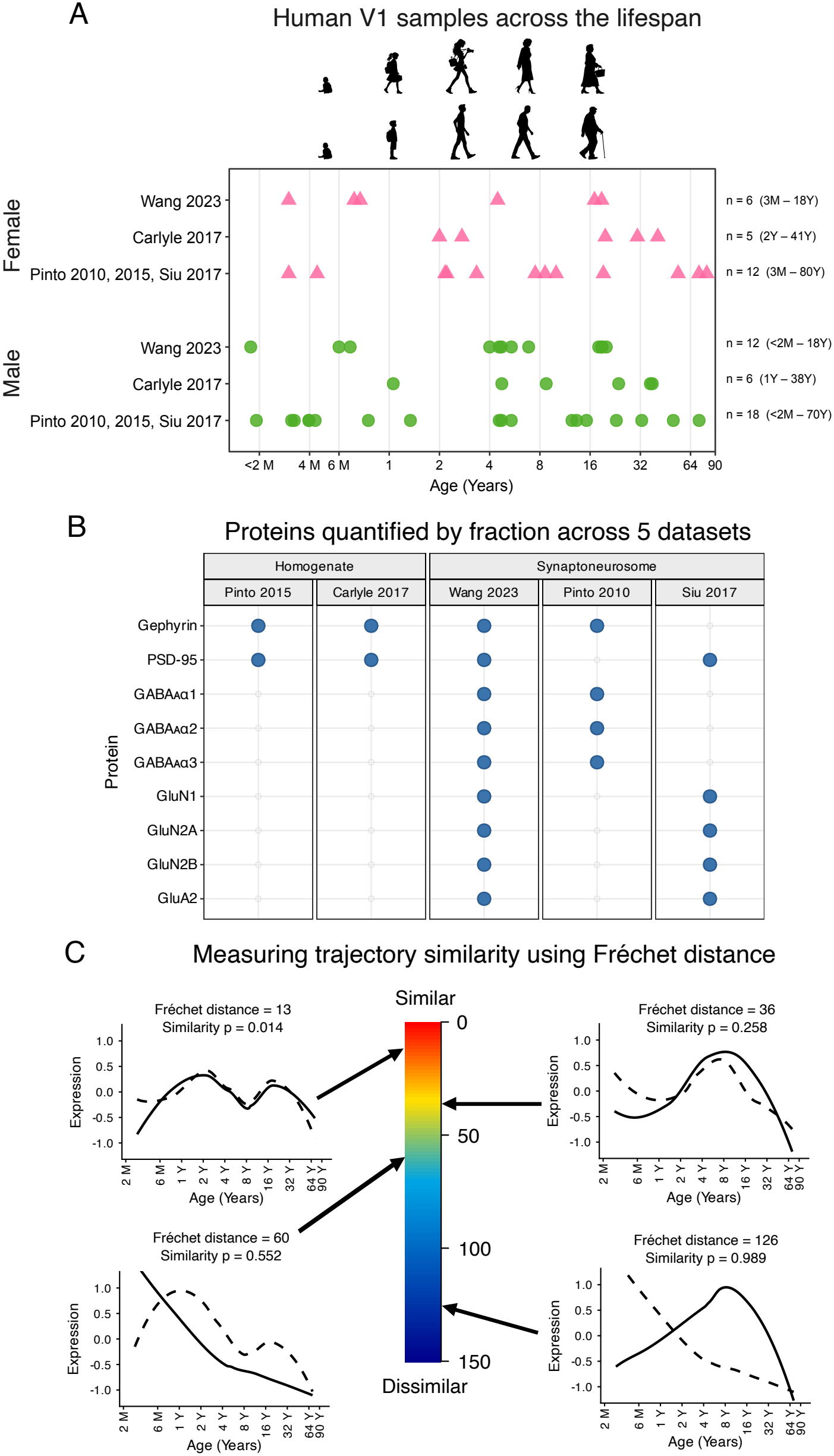
Human primary visual cortex (V1) samples across the lifespan. (A) Age and sex distribution of the 59 samples across the integrated proteomic datasets (Pinto et al., 2010, 2015; Siu et al., 2017; Carlyle et al., 2017; Wang et al., 2023). The combined dataset comprised 23 females and 36 males spanning 20 days to 80 years of age. Ages are plotted on a logarithmic scale. Magenta triangles represent females and green circles represent males. Sample sizes and age range for each sex and dataset are shown on the right. (B) Coverage of postsynaptic scaffold proteins (gephyrin and PSD-95) and glutamatergic and GABAergic receptor subunits (GABA_A_α1, GABA_A_α2, GABA_A_α3, GluN1, GluN2A, GluN2B, and GluA2) across homogenate and synaptoneurosome fractions in the five integrated proteomic datasets. Blue circles indicate proteins quantified in a given dataset and fraction. (C) Schematic illustrating the use of Fréchet distance to quantify similarity between developmental trajectories. Representative trajectory pairs (solid and dashed lines) are ordered from low Fréchet distance (red; more similar) to high Fréchet distance (dark blue; more dissimilar). Statistical significance of trajectory similarity was assessed using permutation tests (10,000 iterations), in which sample ages were randomly permuted to generate a null distribution of Fréchet distances. One-sided empirical *p*-values represent the proportion of permuted Fréchet distances equal to or smaller than the observed distance. Fréchet distance values and corresponding permutation-derived similarity *p*-values are shown for each example.

In this study, “sex” refers to the biological sex of the tissue donor. None of the donors had a history of neurological or neuropsychiatric disorder, and Supplementary Table 1 provides the demographics. The protein expression data used for the analyses are provided in Supplementary Table 2.

### Constructing lifespan trajectories

We studied sex differences in the development of PSD-95, gephyrin and the receptor subunits using trajectory analyses similar to a previous study examining sex differences in the developing human brain (Monteiro et al., 2026). Lifespan trajectories were constructed separately for each sex and protein by z-scoring the expression values and fitting a LOESS curve (locally estimated scatterplot smoothing) to capture both linear and non-linear changes (loess() function from the *stats* package in R (R Core Team, 2025), degree = 2, span = 0.75). After curve fitting, we extracted 128 values from each protein-sex trajectory across the overlapping age range, providing a standardized representation for downstream analyses. This resolution retained the overall trajectory shape while remaining computationally efficient. We plotted age on a log₂ scale to better visualize the rapid changes during infancy and childhood.

### Dataset integration

Our research group prepared samples for the three studies that used Western blotting (WB) (Pinto et al., 2010, 2015; Siu et al., 2017), and synaptoneurosomes were prepared using a validated centrifugation protocol (Murphy et al., 2014; Balsor and Murphy, 2018; Siu et al., 2018). Two studies used LC-MS/MS to measure protein expression (Carlyle et al., 2017; Wang et al., 2023), and Wang et al (2023) used a sucrose gradient to enrich for the synaptic fraction. Before integrating these datasets, we conducted three complementary quality-control analyses to assess compatibility. First, we used estimation statistics (Calin-Jageman and Cumming, 2019; Ho et al., 2019) to compare protein expression distributions between measurement methods for each fraction and found no differences (Supplementary Fig. S1).

Second, because the datasets covered slightly different developmental age ranges (Fig. 1), we evaluated how closely protein expression from datasets with more limited age ranges (Carlyle et al., 2017; Wang et al., 2023) matched the LOESS curves derived from datasets with the broadest age range (Pinto et al., 2010, 2015; Siu et al., 2017). For each protein and sex, we calculated the mean absolute error (MAE) between the cases in the Wang or Carlyle datasets and the values predicted by the LOESS curves at corresponding ages. We then used leave-one-out cross-validation to estimate prediction error for the reference trajectories. We sequentially excluded each case in the larger dataset, refitted the LOESS curve, and predicted the expression level of the excluded observation. The resulting absolute errors were averaged to obtain a reference MAE. To quantify cross-dataset agreement, we divided the Wang or Carlyle MAE by the corresponding reference MAE and summarized the ratios using the median and interquartile range across protein–sex combinations. Both datasets had agreement ratios near 1 (Wang: 0.84, IQR 0.71–1.16; Carlyle: 0.90, IQR 0.74–1.02), indicating prediction errors comparable to the within-dataset leave-one-out error.

Finally, we assessed whether incorporating the LC-MS/MS data altered the developmental trajectories by comparing LOESS curves fitted to WB alone with curves fitted to the combined datasets. Across all comparisons, the trajectories derived from the combined datasets fell within the 95% confidence intervals of the WB curves (Supplementary Fig. S2), indicating that dataset integration did not significantly alter the estimated developmental patterns. Together, these analyses supported integrating the WB and LC-MS/MS datasets for subsequent analyses.

### Comparing trajectories

To quantify the similarity of lifespan trajectories, we used the Fréchet distance, a curve-similarity metric that compares shapes while preserving the orderly progression of ages (Alt and Godau, 1995). A Fréchet distance of zero indicates identical trajectories, whereas larger values indicate greater divergence (Fig. 1C). We performed these analyses separately in females and males to characterize within-sex developmental relationships between protein trajectories, not to test for sex differences in those relationships.

We assessed developmental similarity between the homogenate and synaptoneurosome fractions for PSD-95 and gephyrin in females and males using a permutation test (10,000 iterations). We randomly permuted ages for the synaptoneurosome data while keeping homogenate fixed. We refitted the LOESS curve to the permuted data and recalculated the Fréchet distance between the curves to generate a null distribution. Because smaller Fréchet distances indicate greater trajectory similarity, we calculated one-sided empirical p-values as the proportion of null Fréchet distances less than or equal to the observed distance.

We quantified developmental similarity between receptor subunits and their corresponding scaffold protein (in both homogenate and synaptoneurosome fractions) using Fréchet distance in females and males. The glutamatergic receptor subunits (GluA2, GluN1, GluN2A, and GluN2B) were compared with PSD-95, and GABAergic receptor subunits (GABA_A_α1, GABA_A_α2, and GABA_A_α3) with gephyrin. We identified receptor-scaffold pairs with similar developmental trajectories using a permutation test in which we permuted receptor age while keeping the scaffold trajectory fixed. To correct for multiple comparisons, we adjusted one-sided *p*-values using the Benjamini–Hochberg false discovery rate (FDR) procedure separately for PSD-95 and gephyrin pairs.

Fréchet distances for all receptor-scaffold pairs were visualized as a heatmap and ordered by hierarchical clustering to examine global patterns of trajectory similarity. We restricted statistical testing to the prespecified scaffold–receptor families, and indicated pairs with FDR-adjusted *q* < 0.05 with an asterisk.

We quantified within-sex differences between homogenate and synaptoneurosomal developmental trajectories using Dynamic Time Warping (DTW) (Giorgino, 2009). We specified the homogenate trajectory as the reference and the synaptoneurosomal trajectory as the query. DTW identified the optimal alignment path by minimizing the cumulative distance between matched trajectory points. Alignments were constrained using a Sakoe–Chiba window (window.size = 13) to limit excessive temporal warping. We calculated the mean temporal shift as the average age difference in years between matched query and reference trajectories.

### Sex-differential expression across the lifespan

To identify when PSD-95, gephyrin, and receptor subunit expression differed between females and males, we applied Differential Expression–Sliding Window Analysis (DE-SWAN) (Lehallier et al., 2019). DE-SWAN uses overlapping age windows to examine protein expression at different developmental stages. We tested three window sizes (± 4, 10 or 20 years) and three thresholds (q=0.001, 0.01, and 0.05) to assess robustness. For each age window, p-values were adjusted using the Benjamini–Hochberg procedure to obtain q-values that account for multiple comparisons.

At each age-window center, we counted proteins showing significant change in differential expression (q < 0.05) and plotted these data. We inspected the plot and used peaks and troughs that were consistent across the parameters tested to define 12 reference ages (0.5, 1, 2, 3, 5, 9, 12, 16, 25, 30, 42, 60 years) for subsequent analysis. At each reference age, we calculated sex-differential expression for PSD-95 and gephyrin (both homogenate and synaptoneurosome) and for each of the seven receptor subunits. We visualized the lifespan pattern of sex differences in a heatmap, with rows representing proteins, columns representing ages, and colour indicating the direction of differential expression between the sexes (magenta: female > male; green: male > female; white: no significant difference).

### Receptor subunit balances

To determine whether sex differences extended beyond individual synaptic proteins to their relative relationships, we calculated pairwise protein indices separately for females and males across the reference ages identified by DE-SWAN. We selected protein pairs *a priori* based on their established roles in synaptic plasticity, including excitatory neurotransmission (GluN1:GluA2), receptor kinetics and maturation (GluN2B:GluN2A; GABA_A_α2:GABA_A_α1). For each protein pair, we calculated a difference index from z-scored, LOESS-fitted expression values after adding a constant offset to ensure positive values. The index was calculated as:

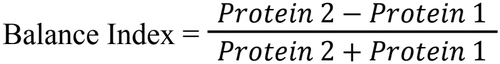

This index ranges from −1 to +1, where negative values (teal) indicate relatively higher levels of Protein 1 (e.g. GluN1) and positive values (orange) indicate relatively higher levels of Protein 2 (e.g. GluA2).

## Results

### Development of total and synaptic PSD-95 and gephyrin

To compare the development of total and synaptic PSD-95 and gephyrin in females and males, we plotted developmental trajectories for the homogenate and synaptoneurosome fractions separately by sex (Fig. 2A). In females, homogenate expression (dotted lines) of both gephyrin and PSD-95 peaked during childhood at 5-7 years, whereas in males it peaked at 8-10 years. The development of the synaptic fractions of PSD-95 and gephyrin (dashed lines) appeared to differ between sexes. In males, synaptoneurosome development for both PSD-95 and gephyrin was similar to that of the homogenate (Fréchet distance similarity for both scaffolds, p<0.05) but shifted slightly later. DTW analysis identified delays of 3.6 years for PSD-95 and 3.2 years for gephyrin for the synaptic fractions. In females, the two fractions showed different developmental patterns (Fréchet distance similarity for both scaffolds, p>0.05), with synaptic gephyrin following an undulating trajectory that reached a minimum at ∼8 years, while synaptic PSD-95 levelled off in early childhood and remained relatively stable through adolescence and adulthood.

**Figure 2.**
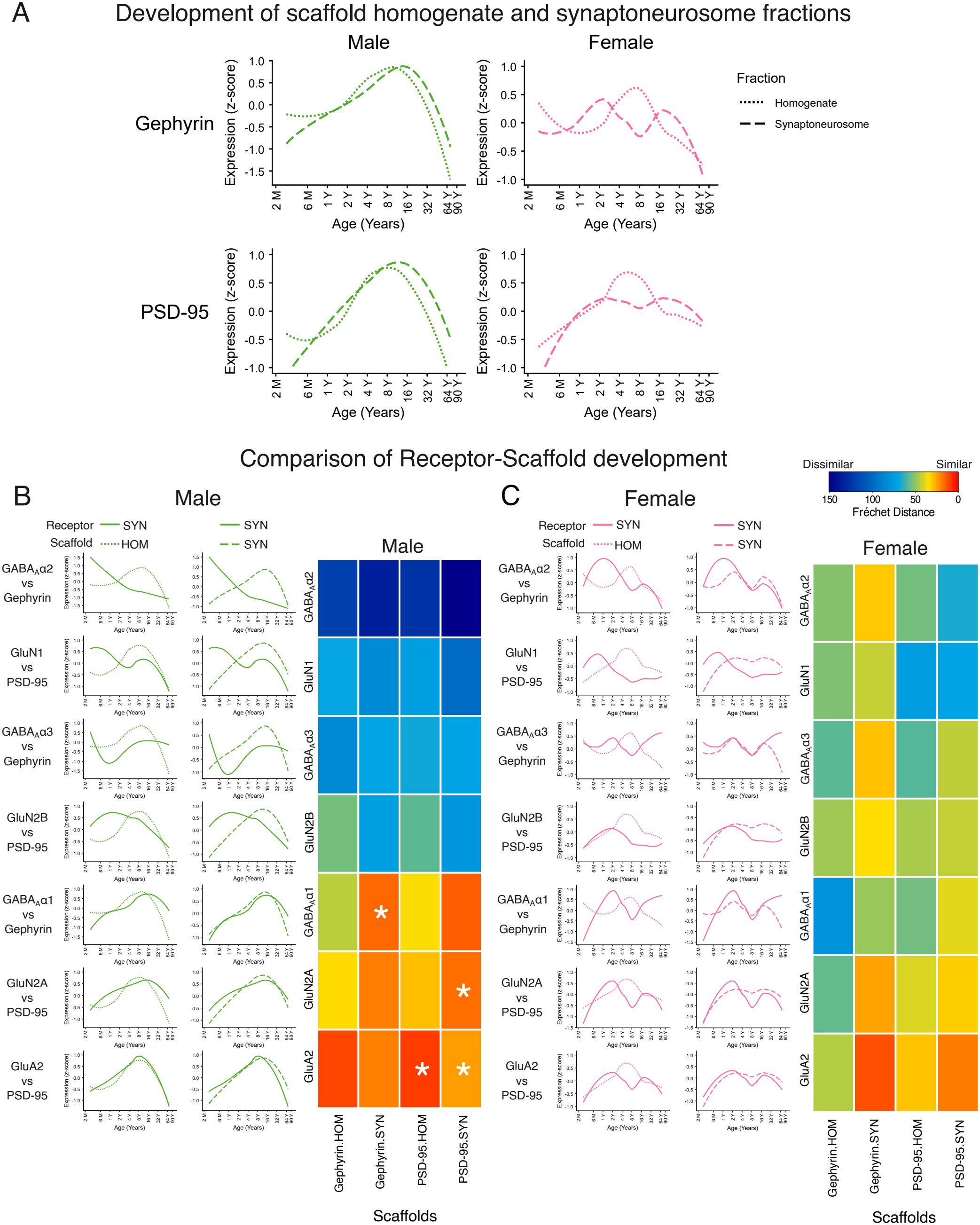
Development of postsynaptic scaffolds and receptor–scaffold relationships in female and male human V1. (A) Developmental trajectories of gephyrin and PSD-95 expression in homogenate (HOM; dotted lines) and synaptoneurosome (SYN; dashed lines) fractions for males (green) and females (magenta). Expression values are plotted as z-scores across logarithmic age. Within-sex comparisons of HOM and SYN trajectories revealed significant similarity for both scaffolds in males ( *p* < 0.05), but not in females. Dynamic time warping (DTW) estimated that synaptoneurosome trajectories were shifted later than homogenate trajectories by 3.6 years for PSD-95 and 3.2 years for gephyrin in males. (B, C) Developmental relationships between receptor subunits and their associated scaffold proteins in males (B) and females (C). Trajectory comparisons (left two columns) show synaptoneurosomal receptor subunit expression (solid lines) compared to their associated scaffold measured in the homogenate fraction (first column; dotted lines) or synaptoneurosome fraction (second column; dashed lines). Heatmaps (right) summarize all pairwise Fréchet distances between each receptor subunit and both scaffold proteins and fractions, with warmer colours indicating greater similarity (lower Fréchet distance) and cooler colours indicating greater dissimilarity (higher Fréchet distance). Asterisks indicate statistically significant trajectory similarity following permutation testing (q < 0.05).

These findings indicate that developmental changes in total PSD-95 and gephyrin protein abundance do not necessarily reflect changes in the synaptic compartment, particularly in females.

### Developmental relationships between receptors and scaffolds differ in females and males

Next, we examined the developmental relationship between receptor subunits and their associated scaffolds separately for females and males (Fig. 2B-C). First, we plotted developmental curves for the receptor subunits (solid lines) and their associated scaffold protein (homogenate (dotted lines) or synaptoneurosome (dashed lines)) in females and males. We then quantified the similarity between receptor and scaffold developmental trajectories using Fréchet distance, visualized the organization in heatmaps for females and males and tested for similarity using permutation testing with FDR. In both sexes, we found a range of developmental patterns between the receptor subunits and scaffold proteins. In males, the receptor plots and heatmap rows were ordered from most dissimilar to most similar receptor-scaffold relationships. The Fréchet distances showed that GABA_A_α2, GABA_A_α3, GluN1, and GluN2B development was most dissimilar from both the homogenate and synaptoneurosome scaffold proteins (blue in the heatmap). In contrast, GABA_A_α1, GluN2A, and GluA2 development in males was similar to their respective scaffolds (*q* < 0.05), especially the synaptic fraction. Inspection of this dichotomous pattern showed that more immature-associated subunits differed, while more mature-associated subunits were similar to scaffold development. In females, receptor and scaffold development showed a different organization, lacking the strong dichotomy between receptor-scaffold relationships seen in males. For example, females showed moderate similarity for all GABAergic receptor subunits with synaptic gephyrin (orange & light green), but only GluA2 showed strong similarity with synaptic PSD-95, and none of the receptor subunits were as dissimilar to their scaffold as found in males.

Together, these findings identify different developmental relationships between receptor subunits and their associated scaffolds in females and males. In males, trajectory similarity was associated with the maturation-related classification of receptor subunits, whereas females showed a more continuous range of receptor–scaffold relationships.

### Developmental receptor subunit balances differ between females and males

These within-sex differences suggest that glutamatergic and GABAergic receptor subunit protein balances that regulate receptor kinetics and plasticity may differ between the sexes. To examine whether the relative expression of receptor subunits followed different developmental patterns in females and males, we plotted three protein-expression balances associated with glutamatergic and GABAergic synaptic maturation: GluN1:GluA2, GluN2B:GluN2A, GABA_A_α2:GABA_A_α1 (Fig. 3A). The developmental shift from more GluN1 to more GluA2 was similar in females and males, but the other two balances showed different patterns between the sexes. In males, the GluN2B:GluN2A and GABA_A_α2:GABA_A_α1 balances followed the pattern predicted from animal models, starting with more of the immature subunit (GluN2B or GABA_A_α2, blue) and shifting to the mature subunit (GluN2A or GABA_A_α1, orange). In females, these balances differed and either fluctuated (GluN2B:GluN2A) across development or lagged (GABA_A_α2:GABA_A_α1) behind the male pattern. These receptor balances suggest that developmental changes in the relative expression of glutamatergic and GABAergic receptor subunits occur at different ages and follow different temporal patterns in females and males.

**Figure 3.**
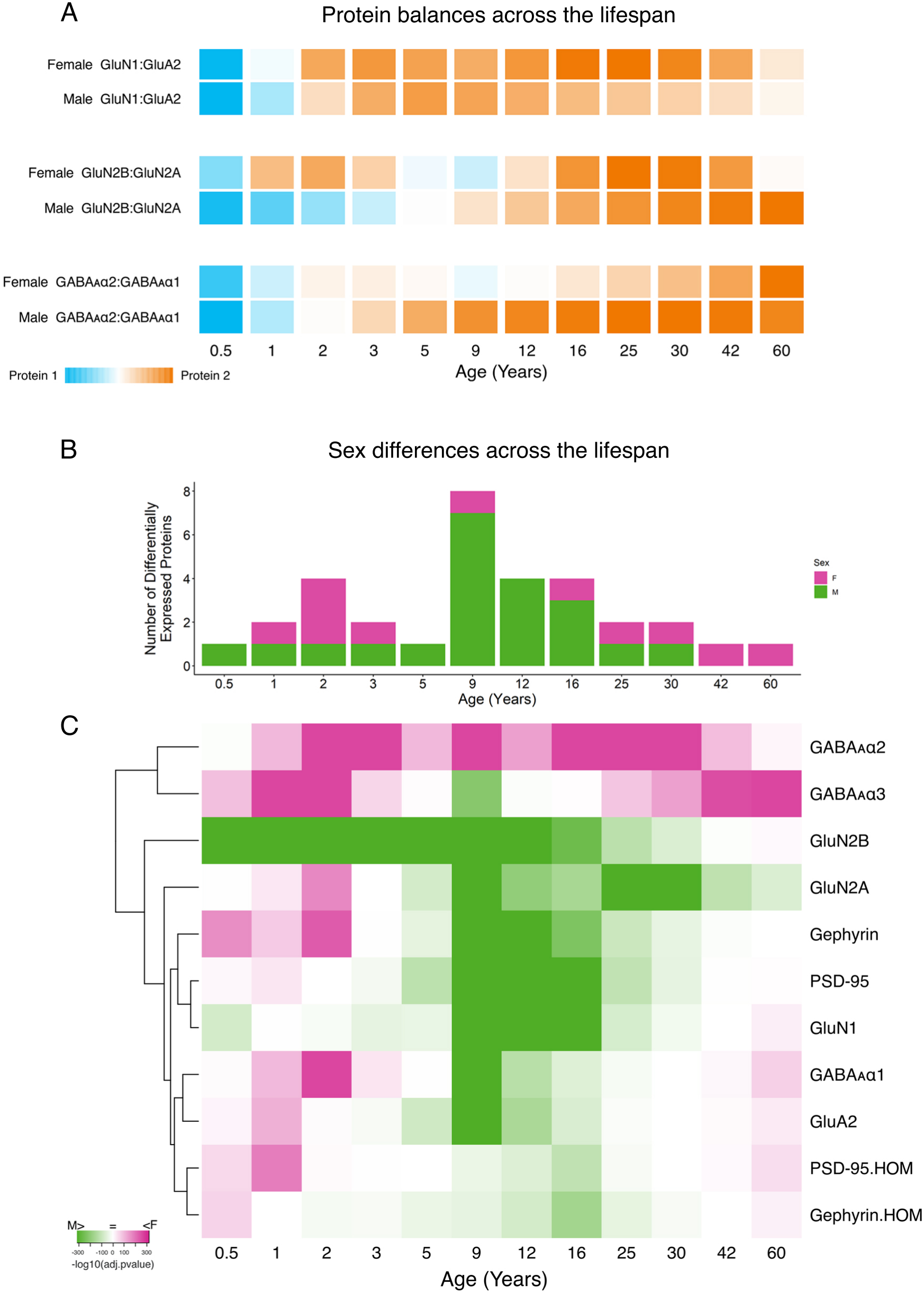
Sex differences in receptor subunit balances and postsynaptic protein expression across development. (A) The heatmap shows the development of three receptor subunit balances separately in females and males. Colours indicate the relative expression of the two receptor subunits in each balance, with blue representing higher relative expression of the first protein and orange representing higher relative expression of the second protein. The balances could range from −1, indicating expression of only the first protein, to 0, reflecting equal expression, to +1, indicating expression of only the second protein. GluN1:GluA2 development was similar in females and males, while GluN2B:GluN2A and GABA_A_α2:GABA_A_α1 showed different patterns between the sexes. Ages correspond to the center of each developmental age window. (B) Stacked bar plot showing the number of postsynaptic scaffold proteins and receptor subunits exhibiting significant sex-differential expression at each age window. Magenta indicates higher expression in females, whereas green indicates higher expression in males. The greatest number of proteins with significant sex differences occurred in the 9-year window when 7 of 11 proteins were male-biased. (C) Differential Expression-Sliding Window Analysis (DE-SWAN) heatmap showing the developmental timing and direction of sex-differential expression. Rows represent postsynaptic scaffold proteins and receptor subunits, and columns represent reference age windows. Magenta indicates higher expression in females and green indicates higher expression in males, with greater colour saturation indicating stronger statistical significance (smaller FDR-adjusted p-values; colour scale bar). Hierarchical clustering (left dendrogram) groups proteins with similar temporal patterns of sex-differential expression across the lifespan. Significant sex differences were identified using DE-SWAN with FDR correction (q < 0.05).

### Sex differences in postsynaptic scaffold and receptor protein expression are concentrated during late childhood and early adolescence

While the preceding analyses characterized developmental relationships within each sex, they did not directly test for differences between females and males. We therefore used Differential Expression–Sliding Window Analysis (DE-SWAN) to identify the ages at which scaffold and receptor subunit expression differed significantly between sexes. First, we identified 12 developmental windows with significant (q < 0.05) sex-dependent changes in protein expression (Supplementary Fig. S3). Next, we identified significant sex differences for each protein and age window and created a heatmap to visualize overall age- and sex-specific protein development (magenta: female > male; green: male > female) (Fig. 3B-C).

We counted the number of proteins that DE-SWAN identified with significant differences in each age window and plotted the frequency of females or males having higher expression. We found a large peak of higher male expression in the 9-year-old window, with 7 of the 11 proteins (Fig. 3B) including all of the glutamatergic receptor subunits, synaptoneurosomal PSD-95 and gephyrin, and GABA_A_α1 (Fig. 3B). Furthermore, some proteins remained male-biased through adolescence (Fig. 3C). For females, a much smaller peak was found in the 2-year-old window (Fig. 3B) that only included GABAergic proteins (Fig. 3C). Inspection of the heatmap showed that only GABAergic proteins had strong female bias and for GABA_A_α2 and GABA_A_α3 that was spread across a wide range of ages.

DE-SWAN identified distinct temporal distributions of sex-biased protein expression. Male-biased expression was concentrated in late childhood, with seven of eleven proteins showing significant differences around 9 years, whereas female-biased expression was predominantly observed among GABAergic proteins across a broader age range (Fig. 3C). Notably, males had higher GluN2B expression up to adolescence, then switched to higher GluN2A expression, a pattern that animal studies have linked to the end of the CP for ocular dominance plasticity (Hensch and Quinlan, 2018). Females, however, showed a different temporal pattern in which only GABAergic proteins, including synaptic gephyrin and receptor subunits, had higher expression than in males.

## Discussion

This study characterizes the lifespan development of PSD-95, gephyrin, and associated glutamatergic and GABAergic receptor subunits in female and male human V1, identifying distinct developmental patterns within each sex and age-dependent sex differences in protein expression. In males, homogenate and synaptoneurosome scaffold expression followed similar developmental trajectories peaking at 8-10 years and 11-14 years, respectively. In contrast, scaffold protein development differed between the homogenate and synaptoneurosome fractions in females, particularly for synaptic gephyrin, whose expression declined during late childhood. Developmental relationships between receptors and scaffolds showed different patterns in females and males. In males, mature-associated receptor subunits (GluN2A, GluA2, GABA_A_α1) developed similarly to their associated scaffolds, whereas immature-associated subunits did not. In females, that developmental dichotomy between receptors and scaffolds was less apparent. These developmental organizations were accompanied by distinct temporal patterns of sex-biased protein expression. Male-biased expression of synaptic scaffolds, glutamatergic receptors, and GABA_A_α1 was concentrated around 9 years, coinciding with the later stages of the sensitive period for amblyopia development in children (Epelbaum et al., 1993; Keech and Kutschke, 1995). In contrast, female-biased expression was less concentrated in a single developmental period, with synaptic gephyrin and GABA_A_α1 showing higher expression around 2 years, while GABA_A_α2 and GABA_A_α3 were female-biased across a broad range of ages.

The divergent development of synaptoneurosome and homogenate fractions for PSD-95 and gephyrin in females suggests that the relationship between these scaffold protein pools may be regulated differently. A similar sex-related dissociation between synaptic and homogenate fractions has been reported for AMPARs in the prefrontal cortex of adult mice, where the synaptic fraction was higher in females, despite no sex difference in total protein expression (Knouse et al., 2022). Further evidence for synaptic differences came from a study of *Syngap1* haploinsufficiency, which found that transmembrane AMPA receptor-associated proteins (TARPs) that tether AMPARs to synaptic PSD-95 were increased in female but not male *Syngap1+/-* rodents (Mastro et al., 2020). Finally, in the hippocampus of *Nf1+/−* mice, females had significantly elevated GABA_A_ receptor expression in the synaptic fraction with no corresponding sex difference in the total fraction (Santos et al., 2023). Together, these studies show that sex differences in synaptic protein expression are not always accompanied by differences in total protein abundance, suggesting that synaptic protein localization and organization may be regulated differently in females and males.

Previous experimental studies show that activity, local protein synthesis, and degradation can selectively affect synaptic protein levels (Topinka and Bredt, 1998; El-Husseini et al., 2002; Yoshii et al., 2003; Maas et al., 2006; Petrini et al., 2014). Synaptic PSD-95 and gephyrin organize excitatory and inhibitory receptors, respectively, through interactions that promote receptor clustering and synaptic maturation (Elias et al., 2008; Tyagarajan and Fritschy, 2014). At excitatory synapses, PSD-95 helps regulate synaptic strength (Schnell et al., 2002; Colledge et al., 2003; Stein et al., 2003; Ehrlich and Malinow, 2004), while neighbouring synapses compete for a limited pool of mobile PSD-95 that can influence the relative strength of individual synapses (Gray et al., 2006). Similarly, gephyrin can be rapidly redistributed from extrasynaptic compartments to the synapse, increasing GABAergic receptor trapping (Petrini et al., 2014). The different developmental patterns of synaptic PSD-95 and gephyrin in females and males may therefore influence receptor recruitment and retention, with potential consequences for synaptic strength. Furthermore, experimental manipulations of PSD-95 and gephyrin have shown that changes in scaffold abundance and clustering can alter the number and size of excitatory and inhibitory synapses (Prange et al., 2004; Lardi-Studler et al., 2007; Keith and El-Husseini, 2008). Thus, differences in synaptic scaffold development between females and males may influence the number and balance of excitatory and inhibitory synapses during V1 maturation.

The developmental relationships between receptor subunits and their associated scaffolds suggest that postsynaptic protein development follows different temporal patterns in females and males. In males, immature-associated receptor subunits (GluN1, GluN2B, GABA_A_α2/α3) developed differently from their associated scaffolds, while mature-associated subunits (GluN2A, GluA2, GABA_A_α1) developed similarly to their associated scaffolds. This organization identifies a temporal dichotomy in receptor and scaffold development in males. In females, comparison of receptor and scaffold development showed a more continuous range of similarities, without a strong separation by receptor maturation. GABAergic subunits showed moderate similarity with gephyrin, while GluA2 had the strongest relationship with PSD-95. Together, these findings suggest that the distinct temporal relationships in females and males may influence when different receptor populations contribute to synaptic maturation and plasticity.

The current study adds the important observation that the previously described developmental patterns (Pinto et al., 2010; Siu et al., 2017; Murphy and Monteiro, 2024) differ by sex. In males, a pronounced separation in receptor–scaffold trajectory similarity is accompanied by a concentration of male-biased expression around 9 years. In females, the more continuous range of receptor–scaffold similarities is accompanied by female-biased expression spread across a broader range of developmental ages. Receptor subunit balances also followed different developmental trajectories, with progressive shifts in males and non-monotonic developmental trajectories in females. The progressive receptor subunit shifts observed in human male V1 resemble developmental patterns reported in animal models, where the subunit transitions and a PSD-95 peak contribute to circuit stabilization and CP closure (Erisir and Harris, 2003; Fagiolini et al., 2004; Huang et al., 2015; Hensch and Quinlan, 2018). The concentration of male-biased expression around 9 years coincides with the later stages of susceptibility to developing amblyopia in children (Epelbaum et al., 1993; Keech and Kutschke, 1995). Given these proteins’ roles in regulating V1 plasticity in animal models, this period may be particularly important for understanding the molecular regulation of plasticity in human V1. Comparable developmental studies in female animal models are lacking, making it difficult to determine whether these patterns are shared across species.

Sex differences in scaffold and receptor development occur during an important period of visual maturation and plasticity (Murphy et al., 2021) when subtle sex differences in visual perception have been reported (Murphy et al., 2026). Furthermore, female sex has been associated with a lower risk of visual acuity regression following treatment for amblyopia (Jia et al., 2022). Studies of V1 plasticity in female and male mice have found sex-dependent modulation of V1 plasticity (Schecter et al., 2023). However, sex differences in molecular development do not necessarily imply differences in visual function or susceptibility to amblyopia. Beyond V1, several animal studies of hippocampal plasticity have identified sex differences in the scaffolds and receptors examined here without concomitant behavioural differences (Jain and Woolley, 2023; Campbell et al., 2024; Le et al., 2024). Thus, the different developmental patterns of scaffold and receptor proteins identified here may influence the mechanisms and timing of V1 plasticity in the two sexes without necessarily producing corresponding differences in visual performance.

Several limitations should be considered. First, because postmortem studies are cross-sectional, we can only address population-level developmental patterns. Second, although synaptoneurosomes are enriched for synaptic proteins, they do not directly resolve protein localization at individual synapses or establish receptor surface localization, synaptic incorporation, or function. Third, trajectory similarity and receptor balance ratios reflect relationships between expression patterns rather than direct physical binding or shared regulatory mechanisms. Finally, because the datasets come from bulk proteomics assays, they do not resolve developmental changes across specific cell types, cortical layers, or circuits needed to fully understand the extent of the sex differences found in this study.

By integrating five proteomic datasets spanning postnatal development through older adulthood, this study identifies distinct patterns of postsynaptic protein development in female and male human V1. Differences in synaptic scaffold trajectories, receptor–scaffold relationships, and developmental receptor subunit balances were accompanied by contrasting temporal distributions of sex-biased protein expression. Most notably, male-biased expression was concentrated in late childhood, whereas female-biased expression was more broadly distributed across development, particularly among GABAergic proteins. Together, these findings indicate that postsynaptic molecular development in human V1 follows different temporal patterns in females and males. Future multimodal studies will be needed to determine how these patterns relate to synaptic organization and experience-dependent visual cortical plasticity.

## Acknowledgements

NSERC Grant RGPIN-2020-06403 awarded to KM, NSERC CGS-D awarded to LM, James Stewart Award to FA and OGS awarded to MP. The funders had no role in study design, data collection and analysis, decision to publish, or manuscript preparation. We recognize that our McMaster University laboratory is located on the traditional territories of the Mississauga and Haudenosaunee nations and within the lands protected by the “Dish with One Spoon” wampum agreement.

