## Supplementary material for "Sex-Biased Development of Postsynaptic Scaffolds and Receptors in Human Visual Cortex": Sup_Figs_1-3

Correspondence should be addressed to Kathryn M. Murphy; kmurphy@mcmaster.ca

Kathryn Murphy, Department of Psychology, Neuroscience & Behaviour, McMaster University, 1280 Main Street West, Hamilton, ON L8S 4K1, Canada.


**The PDF file includes:**

Supplementary Figures 1-3

Legend for Supplementary Tables 1-2

**Other Supplementary Material for this manuscript includes the following:**

Supplementary Table 1

Supplementary Table 2

### 1.1 Supplementary Figures

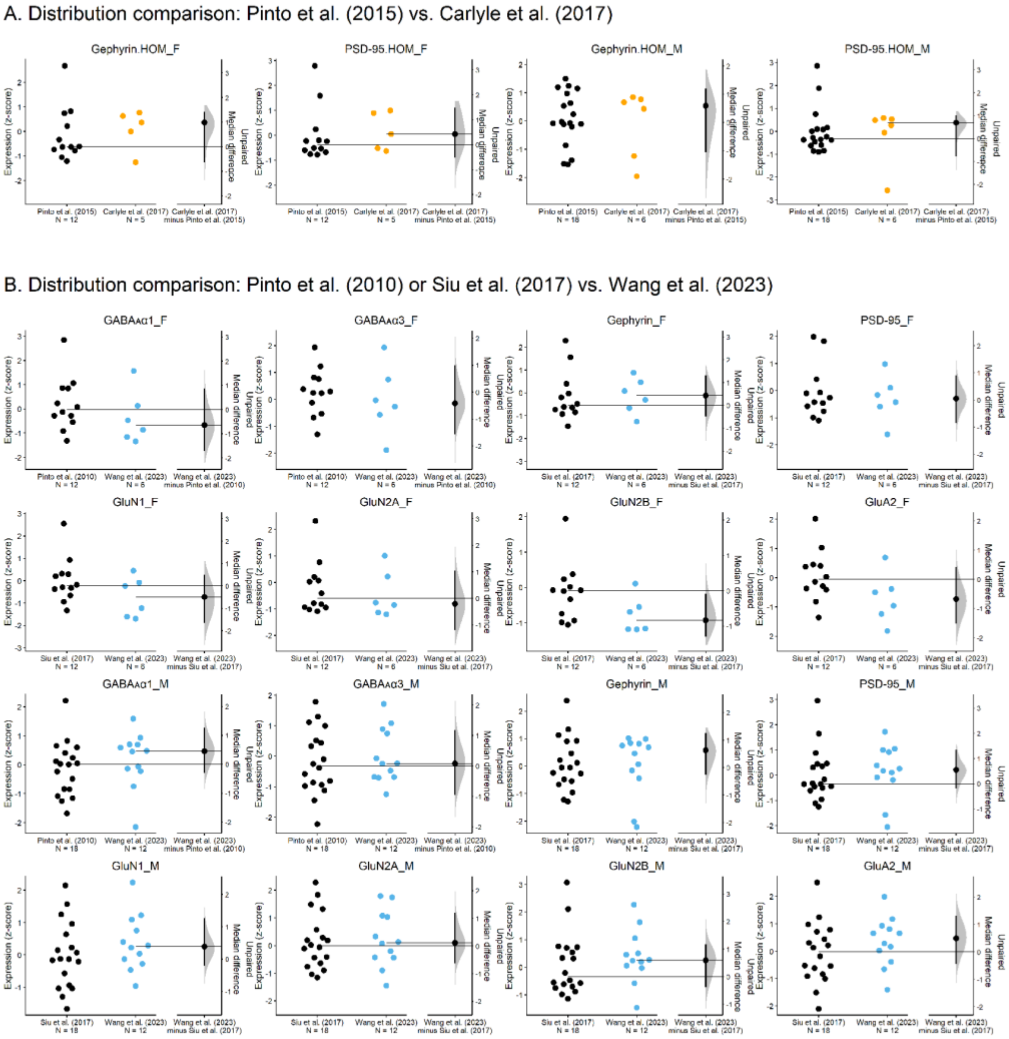


**Supplementary Figure 1. Supplementary Figure 1. Cross-platform estimation statistics comparing protein expression distributions between Western blot and LC-MS/MS datasets.** Gardner–Altman estimation plots compare z-scored protein expression distributions across platforms, stratified by protein and sex (F, female; M, male). Individual sample observations are shown on the left axis (black, Western blot; yellow or blue, LC-MS/MS), with horizontal lines indicating group medians. The right axis shows the unpaired median difference (black dot) and its 95% confidence interval (black bars), alongside the bootstrapped sampling distribution (grey shading). (A) Tissue homogenate comparisons (Pinto et al., 2015 vs. Carlyle et al., 2017). Western blot measurements (black) are compared with LC-MS/MS measurements (yellow) for homogenate Gephyrin (Gephyrin.HOM) and PSD-95 (PSD-95.HOM). (B) Synaptoneurosome comparisons (Pinto et al., 2010 or Siu et al., 2017 vs. Wang et al., 2023). Western blot measurements (black) are compared with LC-MS/MS measurements (blue) across eight synaptic proteins. Across all comparisons, the 95% confidence intervals for the median differences encompass zero, indicating no statistically significant differences in median protein expression between platforms.

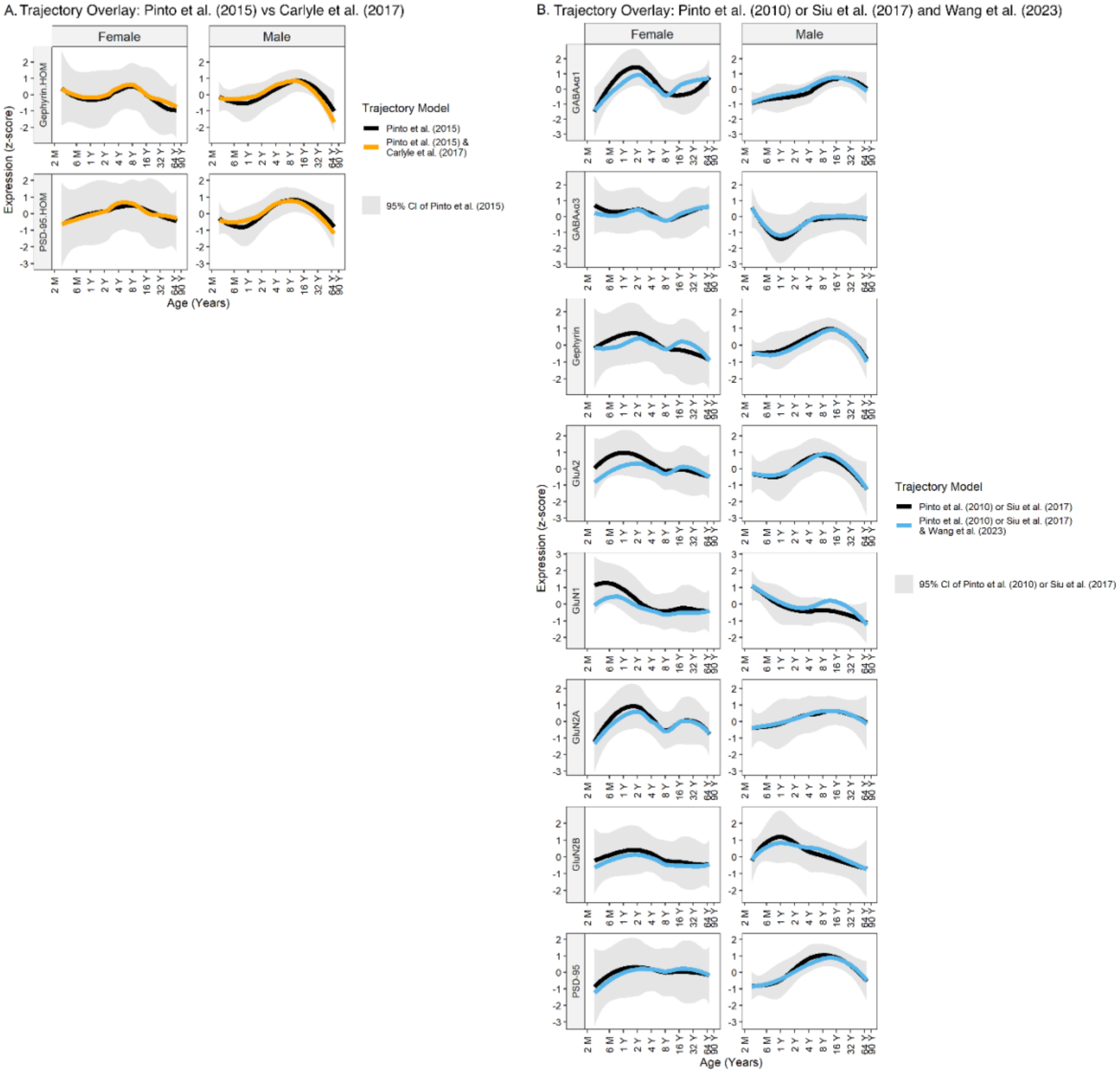


**Supplementary Figure 2. Cross-platform trajectory overlays comparing Western blot reference curves with integrated Western blot and LC-MS/MS LOESS trajectories.** Developmental trajectories of z-scored protein expression are plotted across postnatal age on a $\log_2$ scale for females and males. Black curves represent reference LOESS trajectories fitted to Western blot data alone, with shaded grey ribbons denoting their 95% confidence intervals. Colored curves represent LOESS trajectories fitted to the integrated datasets combining Western blot and LC-MS/MS measurements. (A) Tissue homogenate trajectory comparisons (Pinto et al., 2015 vs. Carlyle et al., 2017). Overlay of Western blot reference trajectories (black) with integrated Western blot and LC-MS/MS trajectories (yellow) for homogenate Gephyrin (Gephyrin.HOM) and PSD-95 (PSD-95.HOM). (B) Synaptoneurosome trajectory comparisons (Pinto et al., 2010 or Siu et al., 2017 vs. Wang et al., 2023). Overlay of Western blot reference trajectories (black) with integrated Western blot and LC-MS/MS trajectories (blue) across eight synaptic proteins. Across all matched proteins and sexes, the integrated trajectories remain within the 95% confidence intervals of the Western blot reference trajectories, supporting the preservation of developmental patterns following cross-platform integration.

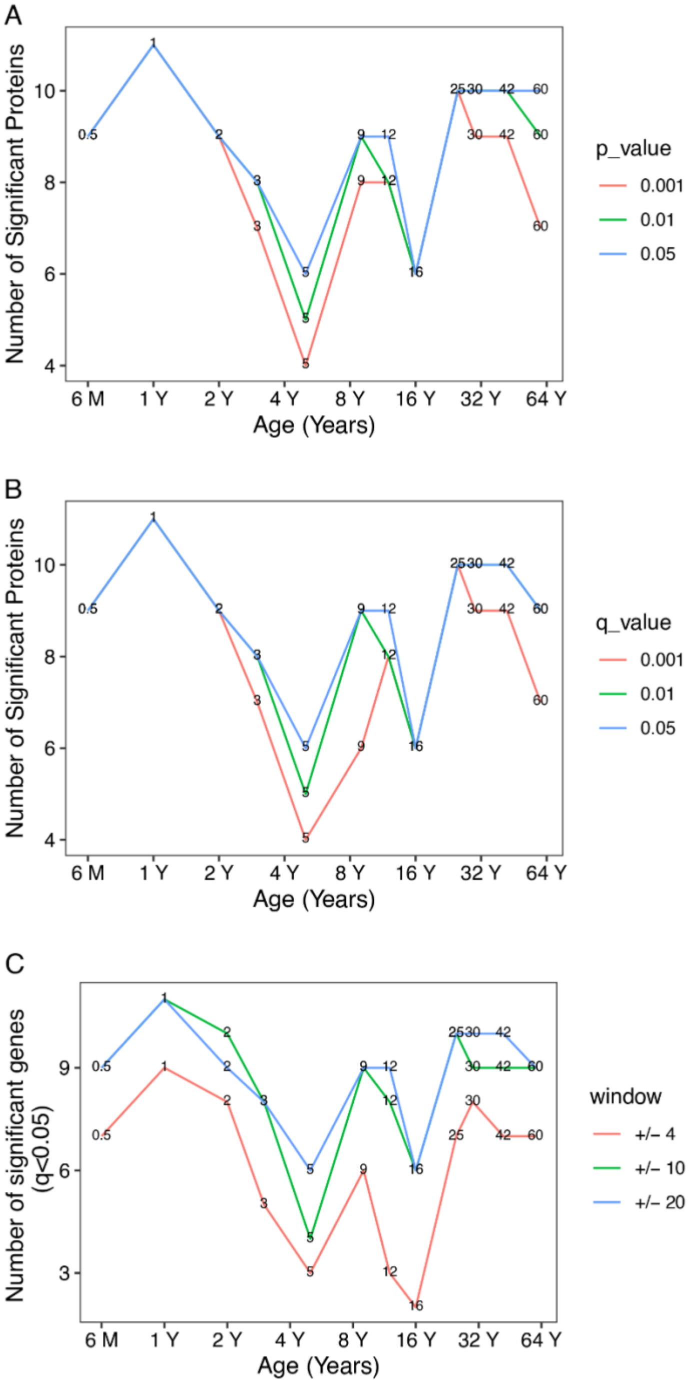


**Supplementary Figure 3**. **Assessing robustness of DE-SWAN**. The number of significantly differentially expressed proteins was quantified across age under different analysis parameters. (A) Varying uncorrected p-value thresholds. (B) Using q-values after Benjamini–Hochberg false discovery rate (FDR) correction. (C) Varying sliding window sizes to assess robustness. Inflection points from these plots were used to define the window center.

### 1.2 Supplementary Tables

**Supplementary Table 1. Donor information for human V1 postnatal samples.** Donor characteristics for the five integrated proteomic datasets, including age, biological sex, post-mortem interval (PMI), and cause of death for each human cortical tissue sample.

**Supplementary Table 2. Protein expression data.** Protein expression measurements for PSD-95, gephyrin, and associated glutamatergic and GABAergic receptor subunits in female and male human V1 across postnatal development (20 days to 80 years). The integrated dataset includes whole homogenate measurements from Pinto et al. (2015) and Carlyle et al. (2017), and synaptoneurosome measurements from Pinto et al. (2010, 2015), Siu et al. (2017), and Wang et al. (2023).
